# An interactive browser for pangenome reference graphs

**DOI:** 10.64898/2026.12.21.775390

**Authors:** Xinxin Bu, Douglass Turner, Arya R. Massarat, Margarita Geleta, Jared Ziv, Human Pangenome Reference Consortium, Alexander G. Ioannidis, Melissa Gymrek

**Affiliations:** Department of Pediatrics, University of California, San Diego, La Jolla, CA 92093, USA; Department of Computer Science and Engineering, University of California, San Diego, La Jolla, CA 92093, USA; Bioinformatics and Systems Biology Graduate Program, Department of Bioengineering, University of California, San Diego, La Jolla, CA 92093, USA; Department of Biomedical Data Science, Stanford University School of Medicine, Stanford, CA 94305, USA; Department of Electrical Engineering and Computer Science, University of California, Berkeley, Berkeley, CA 94720, USA; Genomics Institute, University of California, Santa Cruz, Santa Cruz, CA 95060, USA; Department of Genetics, Stanford University School of Medicine, Stanford, CA 94305, USA; Department of Medicine, Division of Biomedical Informatics, University of California, San Diego, La Jolla, CA 92093, USA

**Keywords:** human pangenome, genome browser, data visualization

## Abstract

The release of the first human pangenome reference by the Human Pangenome Reference Consortium (HPRC) has the potential to transform genomics analysis by enabling more systematic representation of human genetic diversity and reducing biases inherent to analyses that rely on a traditional linear reference genome. As pangenome graphs continue to grow in scale and scope, tools for visualizing the pangenome graph alongside annotation tracks are critical for its adoption in downstream analyses. Here we present the UCSD Pangenome Browser (https://pangenome.ucsd.edu), an interactive pangenome visualization platform that enables fast display of pangenome graphs for requested genes or genomic regions at various resolutions alongside other genomic annotations. The browser supports major data sources included in HPRC release 2, visualizes graph structures at various resolutions including using a novel linear layout algorithm, and renders metadata including assembly-specific gene annotations, point cloud local ancestry inferences (PCLAI), and population metadata. Interactive design of the pangenome browser helps with easy navigation and alignment between the graph and annotations based on individual assemblies and enables backwards compatibility with the GRCh38 and T2T-CHM13 references. We demonstrate example visualizations using HPRC release 2 data for medically relevant regions of the genome. Overall, the UCSD Pangenome Browser enhances the utility of HPRC pangenome resources and greatly increases the accessibility of pangenome visualization to the broader research community.

## Background

The human reference genome has served as the foundation for a wide range of applications in human genomics. However, current widely used reference genomes, including GRCh38 and T2T-CHM13, which consist of linear representations based on a small number of genomes, cannot adequately represent the genetic diversity of human populations. Pangenome references, which represent the sequences of a collection of genomes in a single data structure such as a graph, have the potential to address this gap. In 2023, the Human Pangenome Reference Consortium (**HPRC**) released the first draft human pangenome [1] built from 94 haplotype-resolved assemblies of 47 samples as well as GRCh38 and T2T-CHM13, which captures more than 100Mb of sequence not present in previous references and has been shown to reduce bias inherent in analyses relying on a single linear reference. This was followed by a second release comprising 464 haplotypes from 232 samples [2]. Although the first draft human pangenome reference was released over three years ago, most studies still rely on the linear reference genome, in part because the informatics ecosystem for using and inspecting pangenome datasets is still evolving.

Genome browsers built for the linear reference, such as the UCSC Genome Browser [3] and IGV [4], have proven critical to its applications and research. For the human pangenome to achieve similarly broad adoption, comparable tools for quickly browsing pangenome graphs alongside annotation tracks are essential. Although several pangenome browsers and visualization tools have been developed, none of them fully addresses this need. Sequence Tube Map [5,6] and Bandage [7] enable visualization of graph structures but require considerable bioinformatics expertise to set up and offer limited support for integrating annotations. The web-based UCSC Genome Browser’s [3,8] pangenome tracks, on the other hand, allow users to inspect individual HPRC assemblies but do not display the graph structure, which can be critical for applications such as visualizing structural variation.

To address this bottleneck and make pangenome applications available for the broader research community, we introduce the UCSD Pangenome Browser (https://pangenome.ucsd.edu), a web-based tool for interactively viewing, searching, and analyzing pangenome regions with annotation tracks. The browser currently supports release 2 of the HPRC human pangenome references and includes visualization of two major graph representations (Minigraph [9] and Minigraph-Cactus [10]) at a genomic region of interest based on user queries by gene or genomic coordinates. The browser consists of a frontend interface [11] and a backend API [12], and uses our panCT package [13] for metadata integration and coordinate mapping. This resource is continuously updated to incorporate new releases and annotations from the HPRC.

## Results

The UCSD Pangenome Browser is composed of a backend API (PangenomeAPI) [12] which handles queries to various data sources and a frontend which converts user inputs to API calls and renders data visualizations in a web browser (**Supplementary Fig. 1**). Primary data sources include the minigraph [9] and minigraph-cactus [10] pangenome graphs, individual assemblies and gene annotations, and global and local ancestry metadata released by HPRC [1,2] (**Supplementary Table 1**). The main API query function takes as input a genomic region of interest based on genomic coordinates or gene name, the graph type and HPRC version, and returns the subgraph corresponding to the queried region in addition to node-level metadata. It first extracts the subgraph corresponding to the requested region using either gfabase [14] (for minigraph) or gbz-base [15] (for minigraph-cactus). It then populates node metadata, including assembly coordinates for each haplotype passing through the node and local ancestry coordinates based on point cloud local ancestry inference (PCLAI) [16]. To reduce computational burden, these fields are extracted for each region from a precomputed tabix-indexed metadata file (**Methods**). It then computes 2D layout coordinates of each node. For minigraph graphs, layouts are computed using either the Open Graph algorithms and Data structures Framework (OGDF)’s fast multipole multilevel method (FMMM) layout algorithm [17,18] used by Bandage [7] or alternatively using a novel linearized layout strategy (**Methods**). For minigraph-cactus, layouts are computed using the SequenceTubeMap [5,6] framework. The final outputs are returned in JSON format. An overview of the structure and output of a typical API query are shown in **Supplementary Fig. 2**, and additional API functionality related to minigraph cactus visualizations is described below.

The frontend browser supports multiple types of visualizations of the two graph structures (minigraph and minigraph-cactus) as well as interactions between the graph-based and linear genome representations based on individual assemblies (**Fig. 1**), for regions of up to 1,000,000 bp. The default view displays minigraph subgraphs for the region of interest, which primarily capture larger variants >50bp, using the Bandage FMMM layout. Mousing over a node displays the node ID and the basepair length of the node, while right-clicking a node provides options to copy the node’s base pair sequence, a list of assemblies and their coordinates that traverse the node, or enter the more detailed minigraph-cactus layout view. Users can display multiple data layers on top of the graph, using either the “assembly”, “population”, or “PCLAI” views, each of which displays different metadata with distinct color coding and interactive methods. The “assembly” view is the default display. It enables selecting individual assemblies, which highlights the path of nodes traversed by that assembly and shows assembly-specific gene annotations in the linear view (**Fig. 1a-c**). The “population” view allows users to select from available population labels, which colors each node using a heatmap scheme based on the percentage (allele frequency) of haplotypes from that population traversing each node (**Fig. 1d**). Clicking on a node displays the entire list of available populations and corresponding allele frequencies in each. The “PCLAI” view enables selecting individual assemblies and colors each node based on inferred continuous local ancestry coordinates at each node (**Fig. 1e**). This view also displays a separate PCLAI chart showing PCA coordinates of selected assemblies relative to a reference panel at that region.

**Fig. 1:**
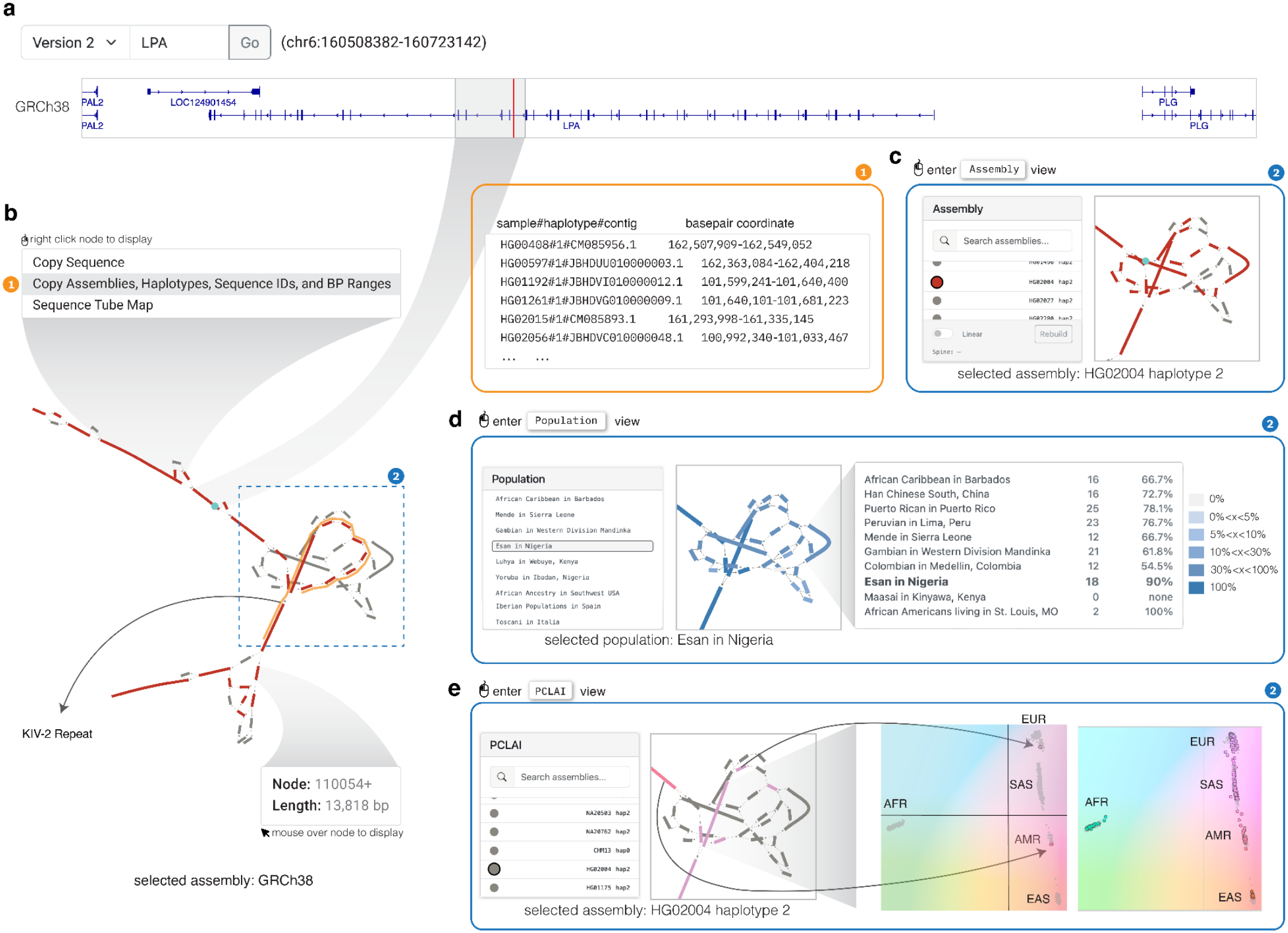
Overview of the UCSD Pangenome Browser minigraph visualizations. **(a) Search bar and gene annotation tracks.** Users can search by gene name or genomic coordinates. The top of the browser shows gene annotations for the selected assembly. **(b) Example minigraph visualization**. An example query for *LPA*, corresponding to chr6:160,508,382-160,723,142 is shown rendered using the Bandage layout with HPRC release 2 data. The orange line marks the GRCh38 coordinates corresponding to the highly polymorphic KIV-2 repeat (~5.5kb per unit) which is a major driver of blood lipoprotein(a) [Lp(a)] levels and cardiovascular disease risk [21]. The red highlighted segments indicate nodes included in the selected assembly (GRCh38). The cyan dot on the graph view corresponds to the red bar on the gene annotation view, showing how users can interactively explore the linear vs. graph view. Right clicking on a node enables copying the ID (assembly, haplotype, and contig ID) and coordinates of contigs traversing that node (boxed in orange on the right). Mousing over a node shows the node ID and length. The blue dashed box indicates the region displayed in panels **(c-e)**, which show various views available for minigraph graphs. **(c) Assembly view**. Users can choose from available assemblies in the graph, which highlights the selected assembly in red (HG02004 haplotype 2 in the example). **(d) Population view**. The graph displays allele frequencies for the selected population using the color scale shown. **(e) PCLAI view**. Selecting an assembly highlights nodes included in the assembly colored by inferred local ancestry coordinates based on PCLAI alongside a PCA chart (left) showing where the selected assembly falls relative to reference samples at that node. Mousing over a node without selecting any assembly will highlight its PCLAI data in every assembly passing through this node in the PCA chart (right) Examples for two nodes are shown in which sample HG02004 haplotype 2 has European-like (pink) and Native American-like (orange) local ancestry.

The browser additionally renders a linear annotation track at the top of the screen based on the requested region and selected assembly. The linear annotation track shows gene annotations based on RefSeqAll [19] for GRCh38 and Comparative Annotation Toolkit (CAT1) [20] lifted-over GENCODE annotation for other assemblies available from HPRC (**Supplementary Table 1**). The graph and annotation track are interactive - mousing over and moving along the graph generates a moving pointer on the annotation track to indicate base-pair-level correspondence, and vice versa, enabling users to easily see the correspondence between the Bandage view and the linear genome layout.

While the Bandage-style layout enables visualization of large structural changes, node positions are somewhat arbitrary and node lengths are not always strictly drawn to scale, obscuring the mapping between the graph and linear annotation tracks. Thus, we introduced an alternative linearization layout option, in which the graph structure is redrawn to linearize the path of an assembly of interest in the graph region. This layout places nodes from the selected assembly such that they are in a linear path and scaled based on bp length, and rearranges the remaining nodes and edges around the linearized path. Switching between assemblies that differ in the requested region changes the linearized layout and the corresponding annotations at the top of the screen (**Supplementary Fig. 3**).

Minigraph represents only allow visualization of larger (>50bp) structural variants between sequences. To enable base-pair resolution inspection, the UCSD Pangenome Browser also supports visualization of minigraph-cactus (MC) graphs for sequences underlying each minigraph node, using the Sequence Tube Map layout [5,6] (**Fig. 2a-c**). After a minigraph layout is rendered, users can access the MC layout by right-clicking any minigraph node of GRCh38. In this view, vertical gray boxes represent nodes in the graph. Hovering over a node shows its node ID, length, and sequence (**Fig. 2b**). Each line represents a different assembly, and the sequence of the assembly can be reconstructed from the series of nodes it traverses. Variants are represented by nodes that are traversed by only a subset of samples. An example single nucleotide variant representation is highlighted in **Fig. 2b**. By default, each assembly track in the MC view is colored by its PCLAI local ancestry coordinates, enabling visualization of ancestry-specific patterns of variation in individual regions. Selecting an individual assembly highlights the assembly’s path and shows a PCLAI view indicating the local ancestry coordinates of that assembly in the selected region (**Fig. 2c**).

**Fig. 2:**
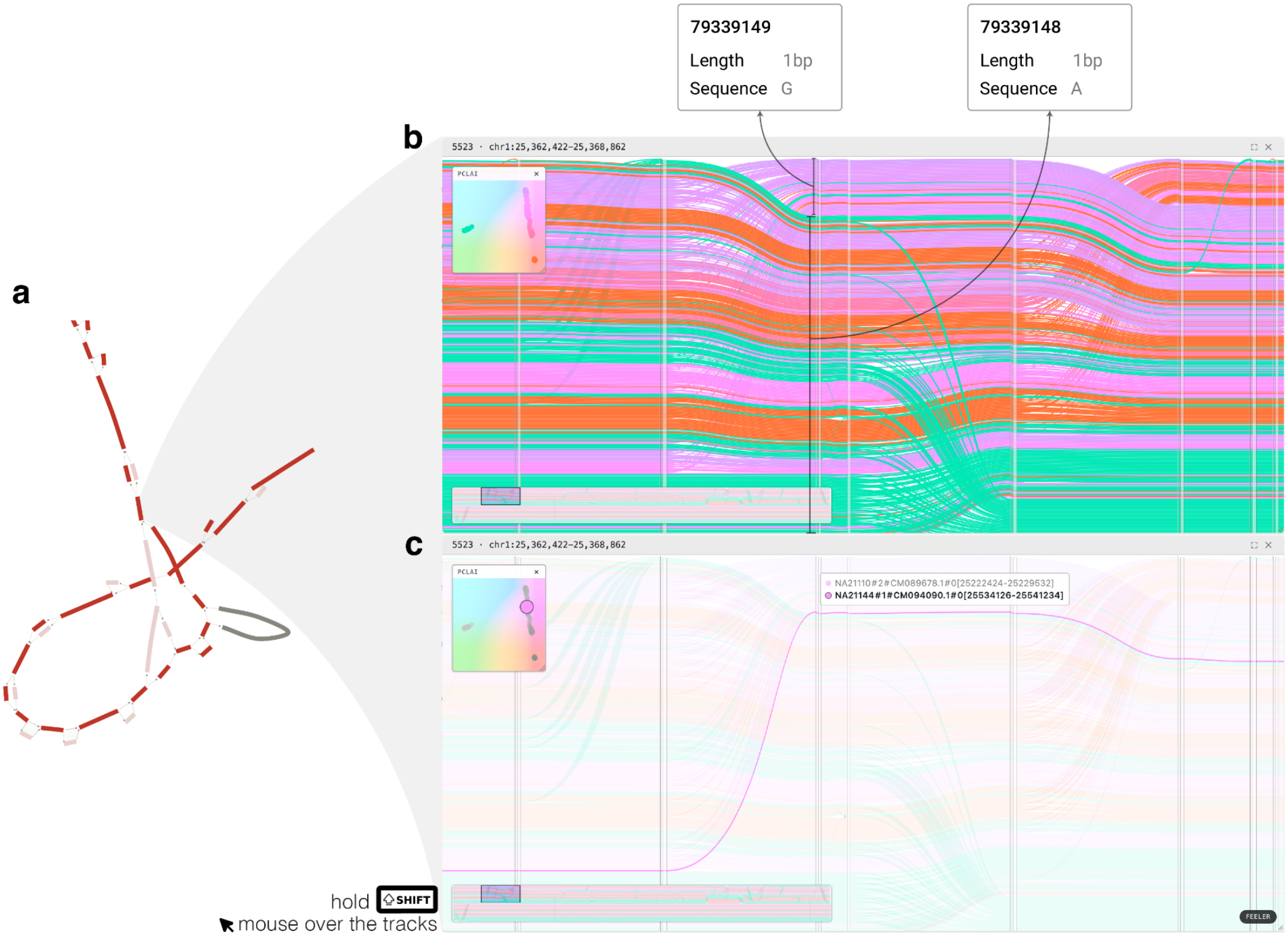
Example minigraph-cactus visualization with SequenceTubeMap. **(a) Zooming into an individual minigraph node.** Right clicking a minigraph node enables the option to view higher resolution minigraph-cactus graphs. The example shows a visualization of minigraph node 5524 (GRCh38#chr1:25,368,862-25,369,849) in the *RHD*/*RHCE* locus (chr1:25240000-25460000). **(b) Default SequenceTubeMap visualization**. In the minigraph-cactus layout, each white vertical column is a Minigraph-Cactus node, and hovering over a node shows its ID, length and basepair sequence. Each assembly is drawn as a path colored by the selected minigraph node’s PCLAI coordinates, which traces through that assembly’s connected path of nodes in the selected region. A small PCLAI chart is shown in the top-left corner showing the local ancestry coordinates of all haplotypes in the region. A zoomed-out overview in the bottom-left corner shows where the current window falls within the whole rendered graph. The layout can be zoomed in and out and dragged left and right. Example node metadata highlighting a single nucleotide variant representation is shown. **(c) Highlighting individual assemblies in the SequenceTubeMap view**. Holding Shift while hovering over a path highlights that assembly’s path and marks its coordinates in the mini PCLAI chart.

## Conclusions

For researchers without prior knowledge of pangenomes, examining a pangenome region requires downloading large reference datasets, installing various tools for subgraphing, file format conversions, and visualization. This process induces a steep learning curve, particularly for researchers without computational expertise. Our Pangenome Browser reduces these steps to a simple query in a web browser, significantly reducing the time and effort one would take to investigate a pangenome region of interest. The browser currently supports visualization of pangenome graphs using multiple layout options at various resolutions, in addition to assembly-specific gene annotation, population frequency, and local ancestry tracks, and extending this framework to include additional assembly-specific tracks is straightforward. Taken together, we anticipate these features will support future pangenome-based studies of structural variant discovery, disease association analyses, variant interpretation, and other applications and contribute to its adoption as the standard human reference for future genomic studies.

## Methods

### Dataset sources

The publicly hosted version of the UCSD Pangenome Browser is built on resources associated with the HPRC-released human pangenome reference. The browser supports HPRC release 2 [2], constructed from 232 samples (464 assemblies) and the two reference genomes. We obtained the minigraph [9] and minigraph-cactus [10] pangenome graphs, CAT gene annotations [20], population metadata, and PCLA I[16] data from the HPRC GitHub repository (https://github.com/human-pangenomics/hpp_pangenome_resources). The PCLAI reference panel was downloaded from the hprc-pclai repository (https://github.com/AI-sandbox/hprc-pclai/tree/main). A full list of datasets used by the browser to date is provided in **Supplementary Table 1**.

### API implementation

#### Subgraph extraction

The data used in UCSD Pangenome Browser is powered by the PangenomeAPI, built using the Python fastAPI framework [22]. The primary API query function extracts a subgraph of the main pangenome graph based on user input. Prior to subgraph extraction, user queries are first converted to GRCh38 coordinates by the frontend (see below). For minigraph graphs, corresponding subgraphs are extracted with gfabase [14] (v0.6.0) using the `gfabase sub` command with non-default parameters `--range chr:start-end`, `--view`, `--cutpoints 1`, and `--guess-ranges`. For minigraph-cactus, subgraphs are extracted with gbz-base [15] (v1.0.1) using the `query` function with non-default parameters `--sample GRCh38 –-contig chr --interval start..end`. In both cases these commands output subgraph files in .gfa format.

#### Assembly coordinate mapping and walk reconstruction

Showing annotation tracks on the graph with base-pair-level correspondence requires an ordered path of nodes, or walk, for each assembly. The two graphs present different problems: The minigraph reference does not include walks; the Minigraph-Cactus graph does include walks, but they are not retained in the gbz-base subgraph output. Re-extracting them from the full graph (~200 GB) at query time would be prohibitively slow. To decrease the runtime and retain the walk information, we annotate nodes based on their coordinates in each assembly and use an ordered list of nodes to reconstruct each walk. However, although both minigraph and minigraph-cactus provide node coordinates on the reference assembly, neither provides coordinates for the remaining assemblies.

We therefore developed a procedure to compute, for every node, the coordinates of that node in each assembly that traverses it. For minigraph, we aligned each assembly back to the reference graph using minigraph’s sequence-to-graph mapping, and filtered alignments shorter than 3Mb. Alignments below this length were observed to be much shorter than typical and occurred mainly in highly complex regions such as telomeres and centromeres, so they were removed to reduce incorrect alignments and noise. At this step, nodes that mapped to more than one region in a target assembly were retained. These duplicated nodes were filtered later during walk reconstruction (see *Node metadata annotation*). Then, for each alignment we computed the coordinates of the assembly aligning to each node. For minigraph-cactus, we traversed each walk (W-line) in the original graph and computed the coordinates of each node along it.

#### Node metadata annotation

The API retrieves per-node metadata from a precomputed tabix-indexed file which is used to annotate each node in the subgraph. Each node in the metadata currently includes a list of assemblies with their coordinates that traverse the node based on the mappings described above. For the minigraph per-node metadata, we also included PCLAI annotations for each assembly in each node. At query time, metadata is retrieved from the tabix index only for nodes in the extracted subgraph, and each assembly’s nodes are ordered by coordinate to regenerate its walk. For minigraph, we delete nodes mapped to more than one region within the extracted subgraph from the regenerated walk to reduce noise.

For PCLAI metadata, for a given assembly, each Minigraph node is assigned a single PCA coordinate and color for each assembly. Notably, PCLAI coordinates are currently available only for nodes included in GRCh38 and are computed for a defined set of windows. PCLAI windows are based on GRCh38 coordinates. When a Minigraph node falls within a single PCLAI window, it is assigned the PCLAI data of that window. When a node spans two PCLAI windows, we apply the inpainting method [23]: if the Euclidean distance between the two windows is below 0.105, the node is assigned the averaged PCLAI data of the two windows; otherwise, the node has undefined PCLAI data and is left unpainted (colored in gray). Nodes spanning three or more PCLAI windows are also left unpainted.

#### Computing graph layouts

The browser supports two layout methods (Bandage [7] and a custom linear layout) for minigraph graphs, and a single layout (SequenceTubeMap [5,6]) for minigraph-cactus graphs.

##### Bandage (minigraph)

By default, minigraph subgraphs are displayed using the layout implemented in the Bandage package. The Bandage algorithm utilizes the Fast Multipole Multilevel Method (FMMM) layout algorithm from the Open Graph Drawing Framework (OGDF) [17,18], which we ported from the main Bandage repository to Python and integrated into our API pipeline. Briefly, each pangenome graph node is first split into multiple internal OGDF nodes, with the number of internal nodes per graph node scaling with the length of the sequence represented by each node. These internal nodes are then passed to the FMMM layout algorithm. The API outputs a list of 2D coordinates for each pangenome node corresponding to each of these internal nodes (example in **Supplementary Fig. 2**), which are used by the frontend (described below) to render the graph visualization.

##### Linear layout (minigraph)

The Bandage layout represents minigraph nodes as curved lines to minimize overlaps between nodes and edges. However, this curved layout makes it difficult to visualize the alignment of the pangenome graph with linear annotations. We therefore developed a method built on top of the Bandage-generated 2D coordinates to optionally linearize the Bandage layout, which renders the path of nodes in the user-selected assembly as a connected straight line and places nodes not traversed by the selected assembly above or below the linearized path. The linearized node lengths are also scaled by their base-pair lengths to align with the annotation tracks.

To build the linearization layout, we first order the spine, the path of nodes that goes through the target assembly which we linearize, via a topological sort over all nodes belonging to the selected assembly. We then scale each node such that its length is proportional to the length (bp) of sequence it represents. Spine, as well as off-spine, nodes are then seeded into their initial positions through a multi-step process. First, we detect bubbles [24], defined as a subgraph that starts from a source node, diverges into two or more paths, and ends at a sink node. Second, the spine is placed node by node following the prior ordering. Whenever a node is placed which is also the source of a bubble, the interior nodes of the bubble are placed in topological order. Interior nodes not belonging to the selected assembly and haplotype are placed off-spine. This process is repeated for any sub-bubbles, anchored at the end of its parent node.

After seeding the initial positions, the final positions are solved using the constrained force-directed layout algorithm from libcola [25], packaged in the Adaptagrams library [26]. Each node is solved as a collection of smaller nodes, using the Bandage technique described above. Constraints are imposed primarily on the spine to ensure alignment on the y-axis and maintenance of the original topological ordering. Nodes which branch off the spine are also offset a fixed distance. The final position is then written to the API output as 2D coordinates, replacing the Bandage coordinates, and rendered in the frontend using the same process as the Bandage Layout.

##### SequenceTubeMap layout (minigraph-cactus)

We ported `tubemap.js`, `config.js`, `common.mjs`, and `config-global.mjs` from the SequenceTubeMap source code into our pipeline. Unaltered, this code creates a very large SVG document that is unusable in a high performance interactive application. We adapted this code to only transmit the underlying sequence tube spine coordinates for significant transmission speed and resource consumption improvements. If the region of the sequence tube map view is requested based on a minigraph node, each assembly track in the output is colored in PCLAI color of the corresponding minigraph node.

### Frontend implementation

The pangenome browser is a web application built with HTML, CSS, Javascript and Typescript. Highly performant pangenome graph rendering and interaction is achieved using the Three.js GPU based 3D library (https://github.com/mrdoob/three.js/). Nodes and edges are implemented as customized three.js Mesh primitives with associated custom GLSL (OpenGL Shading Language) shaders providing the flexibility to select between specific node visualization and interaction styles associated with each of the various metadata types: Assembly, Population, PCLAI.

The SequenceTubeMap is implemented as a single mesh, a table of sequence tube spline coordinates, and a custom GLSL shader. An entire sequence tube map is rendered in real-time in a single GPU draw call. This approach results in massive parallelized rendering speed improvements while simultaneously consuming minimal resources and bandwidth.

The pangenome browser supports gene names as an alternative for locus input. This feature is supported by code adapted from the igv.js project - https://github.com/igvteam/igv.js - and web services hosted at igv.org.

## Declarations

### Ethics approval and consent to participate

Not applicable

### Consent for publication

Not applicable

### Availability of data and materials

All datasets used in the browser are publicly available and listed in **Supplementary Table 1**. Frontend browser code is available at https://github.com/CAST-genomics/pgb. The pangenome API code is available at https://github.com/CAST-genomics/PangenomeAPI. The panCT package used for data processing is available at https://github.com/CAST-genomics/panCT.

### Authors’ contributions

X.B. implemented the PangenomeAPI, performed analyses, supervised development of the linear layout algorithm, and wrote the manuscript. D.T. implemented the browser frontend. A.R.M. contributed to algorithm development for graph metadata annotations. M.Ge. provided PCLAI annotations and input on PCLAI visualizations. J.Z. designed and implemented the linear layout algorithm. A.G.I. supervised integration of PCLAI data into the browser. M.Gy. conceived the project, obtained funding, ported Bandage layout code to Python, and helped write the manuscript.

## Acknowledgements

We thank Julian Lucas, Tiffany Amariuta, and Brittany Leger for helpful feedback on the browser design and implementation.

## Additional author information

Author information for the HPRC2 banner author are included below.

Human Pangenome Reference Consortium Version 2 Authors

Derek Albracht^1^, Ivan A. Alexandrov^2^, Jamie Allen^3^, Alawi A. Alsheikh-Ali^4^, Nicolas Altemose^5^, Casey Andrews^6^, Dmitry Antipov^7^, Lucinda Antonacci-Fulton^1^, Alexander Arguello^8^, Mobin Asri^9^, Marcelo Ayllon^10^, Jennifer R. Balacco^11^, Floris P. Barthel^12^, Edward A. Belter Jr^1^, Halle D. Bender^9^, Andrew P. Blair^9^, Davide Bolognini^13^, Katherine E. Bonini^14^, Christina Boucher^15^, Guillaume Bourque^16,17,18^, Silvia Buonaiuto^19^, Shuo Cao^19^, Andrew Carroll^20^, Ann M. Mc Cartney^21^, Monika Cechova^9^, Mark J.P. Chaisson^22^, Pi-Chuan Chang^20^, Xian Chang^9^, Jitender Cheema^3^, Haoyu Cheng^23^, Claudio Ciofi^24^, Hiram Clawson^9^, Sarah Cody^1^, Vincenza Colonna^19^, Holland C. Conwell^25^, Robert Cook-Deegan^26^, Mark Diekhans^9^, Maria Angela Diroma^24^, Daniel Doerr^27,28,29^, Zheng Dong^6^, Danilo Dubocanin^5^, Richard Durbin^30,31^, Jana Ebler^27,32^, Evan E. Eichler^10,33^, Jordan M. Eizenga^9^, Parsa Eskandar^9^, Eddie Ferro^15^, Anna-Sophie Fiston-Lavier^34,35^, Sarah M. Ford^25^, Willard W. Ford^36^, Giulio Formenti^11^, Adam Frankish^3^, Mallory A. Freeberg^3^, Qichen Fu^6^, Stephanie M. Fullerton^37^, Robert S. Fulton^1^, Shenghan Gao^38^, Yan Gao^39^, Gage H. Garcia^10^, Obed A. Garcia^40^, Joshua M.V. Gardner^9^, Shilpa Garg^41^, Erik Garrison^19^, Nanibaa’ A. Garrison^42,43,44^, John E. Garza^1^, Margarita Geleta^45,46^, Mohammadmersad Ghorbani^47^, Tina A. Graves-Lindsay^1^, Richard E. Green^25^, Carol W. Greider^48^, Cristian Groza^49^, Bida Gu^22^, Andrea Guarracino^12,19^, Melissa Gymrek^50^, Maximilian Haeussler^9^, Leanne Haggerty^3^, Ira M. Hall^51,52^, Nancy F. Hansen^7^, Yue Hao^12^, Mohammad Amiruddin Hashmi^4^, David Haussler^9^, Prajna Hebbar^9^, Peter Heringer^27,28,29^, Glenn Hickey^9^, Todd L. Hillaker^9^, S. Nakib Hossain^3^, Neng Huang^39,53^, Sarah E. Hunt^3^, Toby Hunt^3^, Alexander G. Ioannidis^5,9,46^, Nafiseh Jafarzadeh^9^, Nivesh Jain^11^, Erich D. Jarvis^11,33^, Maryam Jehangir^12^, Juan Jiang^6^, Eimear E. Kenny^14^, Juhyun Kim^7^, Bonhwang Koo^11^, Sergey Koren^7^, Milinn Kremitzki^1,6^, Charles H. Langley^54^, Ben Langmead^55^, Heather A. Lawson^6^, Daofeng Li^6^, Heng Li^39,53^, Ronghan Li^6^, Wen-Wei Liao^51,52^, Jiadong Lin^10^, Tianjie Liu^6^, Glennis A. Logsdon^38^, Ryan Lorig-Roach^9^, Jonathan LoTempio Jr^21,56^, Hailey Loucks^9^, Jane E. Loveland^3^, Jianguo Lu^57^, Shuangjia Lu^51,52^, Julian K. Lucas^9^, Walfred Ma^22^, Juan F. Macias-Velasco^1,6,58^, Kateryna D. Makova^59^, Maximillian G. Marin^39,53^, Christopher Markovic^1^, Tobias Marschall^27,32^, Franco L. Marsico^19^, Fergal J. Martin^3^, Mira Mastoras^9^, Capucine Mayoud^34^, Brandy McNulty^9^, Jack A. Medico^11^, Julian M. Menendez^9^, Karen H. Miga^9^, Anna Minkina^60^, Matthew W. Mitchell^61^, Saswat K. Mohanty^62^, Younes Mokrab^47,63,64^, Jean Monlong^65^, Shabir Moosa^47^, Avelina Moreno-Ochando^66,67^, Shinichi Morishita^68^, Jonathan M. Mudge^3^, Katherine M. Munson^10^, Njagi Mwaniki^69^, Nasna Nassir^4^, Chiara Natali^24^, Shloka Negi^9^, Lingbin Ni^10^, Adam M. Novak^9^, Faith Okamoto^9^, Keisuke K. Oshima^38^, Pilar N. Ossorio^70,71^, Chie Owa^68^, Sadye Paez^11^, Benedict Paten^9^, Clelia Peano^13,72^, Adam M. Phillippy^7,55,73,74^, Brandon D. Pickett^7^, Laura Pignata^19^, Nadia Pisanti^69^, David Porubsky^10,75^, Pjotr Prins^19^, Timofey Prodanov^27,32^, Anandi Radhakrishnan^9^, T. Rhyker Ranallo-Benavidez^12^, Brian J. Raney^9^, Mikko Rautiainen^76^, Alessandro Raveane^13^, Andreas Rechtsteiner^48^, Luyao Ren^10,33^, Arang Rhie^7^, Fedor Ryabov^77,78^, Samuel Sacco^25^, Farnaz Salehi^19^, Michael C. Schatz^55,79^, Laura B. Scheinfeldt^80^, Aarushi Sehgal^36^, William E. Seligmann^25^, Mahsa Shabani^81^, Kishwar Shafin^20^, Shadi Shahatit^34^, Ruhollah Shemirani^14^, Vikram S. Shivakumar^55^, Swati Sinha^3^, Jouni Sirén^9^, Linnéa Smeds^62^, Steven J. Solar^7^, Marco Sollitto^11,24^, Nicole Soranzo^13,30,82^, Andrew B. Stergachis^10,60^, Marie-Marthe Suner^3^, Yoshihiko Suzuki^68^, Arda Söylev^27,32^, Ahmad Abou Tayoun^83,84^, Jack A.S. Tierney^3^, Chad Tomlinson^1^, Francesca Floriana Tricomi^3^, Mohammed Uddin^4,85^, Matteo Tommaso Ungaro^25,86^, Rahul Varki^15^, Flavia Villani^19^, Ivo Violich^9^, Mitchell R. Vollger^87^, Brian P. Walenz^7^, Charles Wang^88^, Lisa E. Wang^14^, Ting Wang^1,6,58^, Aaron M. Wenger^89^, Conor V. Whelan^11^, Zilan Xin^6^, Zheng Xu^6^, Kai Ye^90^, DongAhn Yoo^10^, Wenjin Zhang^6^, Ying Zhou^39^, Xiaoyu Zhuo^6^, Giulia Zunino^13^

## Affiliations

^1^ McDonnell Genome Institute, Washington University School of Medicine, St. Louis, MO 63108, USA

^2^ Department of Human Molecular Genetics and Biochemistry, Faculty of Medical and Health Sciences, Tel Aviv University, Tel Aviv 69978, Israel

^3^ European Molecular Biology Laboratory, European Bioinformatics Institute (EMBL-EBI), Wellcome Genome Campus, Hinxton, Cambridge CB10 1SD, UK

^4^ Center for Applied and Translational Genomics (CATG), Mohammed Bin Rashid University of Medicine and Health Sciences, Dubai Health, Dubai, UAE

^5^ Department of Genetics, Stanford University, Palo Alto, CA 94304 USA

^6^ Department of Genetics, Washington University School of Medicine, St. Louis, MO 63110, USA

^7^ Genome Informatics Section, Center for Genomics and Data Science Research, National Human Genome Research Institute, National Institutes of Health, Bethesda, MD 20892, USA

^8^ Division of Genome Sciences, National Human Genome Research Institute, Bethesda, MD 20871 USA

^9^ UC Santa Cruz Genomics Institute, University of California, Santa Cruz, CA 95060, USA

^10^ Department of Genome Sciences, University of Washington School of Medicine, Seattle, WA 98195, USA

^11^ The Vertebrate Genome Laboratory, The Rockefeller University, New York, NY 10065, USA

^12^ Bioinnovation and Genome Sciences, The Translational Genomics Research Institute (TGen), Phoenix, AZ 85004, USA

^13^ Human Technopole, Milan, Italy

^14^ Institute for Genomic Health, Icahn School of Medicine at Mount Sinai, New York, NY 10029, USA

^15^ Department of Computer and Information Science and Engineering, University of Florida, Gainesville, FL 32611, USA

^16^ Canadian Center for Computational Genomics, McGill University, Montréal, QC H3A 0G1, Canada

^17^ Department of Human Genetics, McGill University, Montréal, QC H3A 0G1, Canada

^18^ Victor Phillip Dahdaleh Institute of Genomic Medicine, Montréal, QC H3A 0G1, Canada

^19^ Department of Genetics, Genomics and Informatics, University of Tennessee Health Science Center, Memphis, TN 38163, USA

^20^ Google LLC, Mountain View, CA 94043, USA

^21^ Institute of Clinical and Translational Sciences, University of California, Irvine, CA 92697, USA

^22^ Quantitative and Computational Biology, University of Southern California, Los Angeles, CA 90089, USA ^23^ Department of Biomedical Informatics and Data Science, Yale School of Medicine, New Haven, CT 06510, USA

^24^ Department of Biology, University of Florence, Sesto Fiorentino, FI 50019, Italy

^25^ Department of Ecology and Evolutionary Biology, University of California, Santa Cruz, CA 95060, USA

^26^ Arizona State University, Consortium for Science, Policy & Outcomes, Washington, DC 20006, USA

^27^ Center for Digital Medicine, Heinrich Heine University Düsseldorf, Düsseldorf, NRW, DE

^28^ Department for Endocrinology and Diabetology at the Medical Faculty and University Hospital Düsseldorf, Heinrich Heine University Düsseldorf, Düsseldorf, NRW, DE

^29^ Paul-Langerhans-Group Computational Diabetology, German Diabetes Center (DDZ) and Leibniz Institute for Diabetes Research, Düsseldorf, NRW, DE

^30^ Wellcome Sanger Institute, Genome Campus, Hinxton, CB10 1RQ, UK

^31^ Department of Genetics, University of Cambridge, Cambridge, CB2 3EH, UK

^32^ Institute for Medical Biometry and Bioinformatics, Medical Faculty and University Hospital Düsseldorf, Heinrich Heine University, Düsseldorf, NRW, DE

^33^ Howard Hughes Medical Institute, Chevy Chase, MD 20815, USA

^34^ ISEM, Univ Montpellier, CNRS, IRD, Montpellier, FR

^35^ Institut Universitaire de France, Paris, FR

^36^ Department of Computer Science and Engineering, University of California San Diego, La Jolla, CA 92093, USA

^37^ Department of Bioethics & Humanities, University of Washington School of Medicine, Seattle, WA 98195, USA

^38^ Department of Genetics, Epigenetics Institute, Perelman School of Medicine, University of Pennsylvania, Philadelphia, PA 19104, USA

^39^ Department of Data Science, Dana-Farber Cancer Institute, Boston, MA 02215, USA

^40^ Department of Anthropology, University of Kansas, Lawrence, KS 66045, USA

^41^ School of Health Sciences, University of Manchester, Manchester M13 9PL, UK

^42^ Traditional, ancestral and unceded territory of the Gabrielino/Tongva peoples, Institute for Society & Genetics, University of California, Los Angeles, Los Angeles, CA 90095, USA

^43^ Traditional, ancestral and unceded territory of the Gabrielino/Tongva peoples, Institute for Precision Health, David Geffen School of Medicine, University of California, Los Angeles, Los Angeles, CA 90095, USA

^44^ Traditional, ancestral and unceded territory of the Gabrielino/Tongva peoples, Division of General Internal Medicine & Health Services Research, David Geffen School of Medicine, University of California, Los Angeles, Los Angeles, CA 90095, USA

^45^ Department of Electrical Engineering and Computer Science, University of California, Berkeley, Berkeley, CA 94720, USA

^46^ Department of Biomedical Data Science, Stanford University School of Medicine, Stanford, CA 94305, USA

^47^ Medical and Population Genomics Lab, Sidra Medicine, Doha, Qatar

^48^ Department of Molecular Cell and Developmental Biology, University of California, Santa Cruz, CA, USA

^49^ Montreal Heart Institute, Montréal, QC, Canada

^50^ Department of Pediatrics, University of California San Diego, La Jolla, CA 92093, USA

^51^ Center for Genomic Health, Yale University School of Medicine, New Haven, CT 06510, USA

^52^ Department of Genetics, Yale University School of Medicine, New Haven, CT 06510, USA

^53^ Department of Biomedical Informatics, Harvard Medical School, Boston, MA 02115, USA

^54^ Department of Evolution and Ecology and the Center for Population Biology, University of California, One Shields, Davis, CA 95616, USA

^55^ Department of Computer Science, Johns Hopkins University, Baltimore, MD 21218, USA

^56^ Department of Pediatrics, Division of Genetics, School of Medicine, University of California, Irvine, CA 92697, USA

^57^ Sun Yat-sen University, Guangzhou, China

^58^ Edison Family Center for Genome Sciences & Systems Biology, Washington University School of Medicine, St. Louis, MO 63110, USA

^59^ Department of Biology and Center for Medical Genomics, Penn State University, University Park, PA 16802, USA

^60^ Division of Medical Genetics, Department of Medicine, University of Washington School of Medicine, Seattle, WA 98195, USA

^61^ The Jackson Laboratory for Genomic Medicine, Farmington, CT 06032, USA

^62^ Department of Biology, Penn State University, University Park, PA 16802, USA

^63^ Department of Biomedical Science, College of Health Sciences, Qatar University, Doha, Qatar

^64^ Department of Genetic Medicine, Weill Cornell Medicine-Qatar, Doha, Qatar

^65^ IRSD - Digestive Health Research Institute, University of Toulouse, INSERM, INRAE, ENVT, UPS, Toulouse, FR

^66^ MATCH biosystems, S.L., Elche, Spain

^67^ Universidad Miguel Hernández de Elche, Elche, Spain

^68^ Department of Computational Biology and Medical Sciences, The University of Tokyo, Kashiwa, Chiba 277-8561, Japan

^69^ Department of Computer Science, University of Pisa, Pisa, Italy

^70^ Law School, University of Wisconsin-Madison, Madison, WI 53706, USA

^71^ Morgridge Institute for Research, Madison, WI 53715, USA

^72^ Institute of Genetics and Biomedical Research, UoS of Milan, National Research Council, Milan, Italy

^73^ Department of Biomedical Engineering, Johns Hopkins University, Baltimore, MD 21218, USA

^74^ Department of Genetic Medicine, Johns Hopkins University School of Medicine, Baltimore, MD 21205, USA

^75^ Genome Biology Unit, European Molecular Biology Laboratory (EMBL), Heidelberg, DE

^76^ Institute for Molecular Medicine Finland, Helsinki Institute of Life Science, University of Helsinki, Helsinki, Finland

^77^ The Center for Bio- and Medical Technologies, Moscow, RUS

^78^ Centre for Biomedical Research and Technology, HSE University, Moscow, RUS

^79^ Department of Biology, Johns Hopkins University, Baltimore, MD 21218, USA

^80^ Coriell Institute for Medical Research, Camden, NJ 08103, USA

^81^ University of Amsterdam, Amsterdam, Netherlands

^82^ School of Clinical Medicine, University of Cambridge, Cambridge, CB2 0SP, UK

^83^ Center for Genomic Discovery, Mohammed Bin Rashid University, Dubai Health, UAE

^84^ Dubai Health Genomic Medicine Center, Dubai Health, UAE

^85^ GenomeArc Inc, Mississauga, ON, Canada

^86^ Department of Biology and Biotechnologies “Charles Darwin”, University of Rome “La Sapienza”, Rome 00185, IT

^87^ Department of Human Genetics and Utah Center for Genetic Discovery, University of Utah, Salt Lake City, UT, USA

^88^ Center for Genomics, Loma Linda University School of Medicine, Loma Linda, CA 92350, USA

^89^ PacBio, Menlo Park, CA 94025, USA

^90^ The first affiliated hospital of Xi’an Jiaotong University, Xi’an Jiaotong University, Xi’an, Shaanxi, 710049, China

Human Pangenome Reference Consortium Version 2 Funding Statement

We would like to acknowledge the National Human Genome Research Institute (NHGRI) for funding the following grants supporting the creation of the human pangenome reference: U41HG010972, U01HG010971, U01HG013760, U01HG013755, U01HG013748, U01HG013744, R01HG011274, and the Human Pangenome Reference Consortium (BioProject ID: PRJNA730823). This research was supported in part by the Intramural Research Program of the National Institutes of Health (NIH). The contributions of the NIH author(s) are considered Works of the United States Government. The findings and conclusions presented in this paper are those of the author(s) and do not necessarily reflect the views of the NIH or the U.S. Department of Health and Human Services. This work utilized the computational resources of the NIH HPC Biowulf cluster (https://hpc.nih.gov).

