## Supplementary Material for "An interactive browser for pangenome reference graphs"

### Supplementary Figures

#### Supplementary Fig. 1

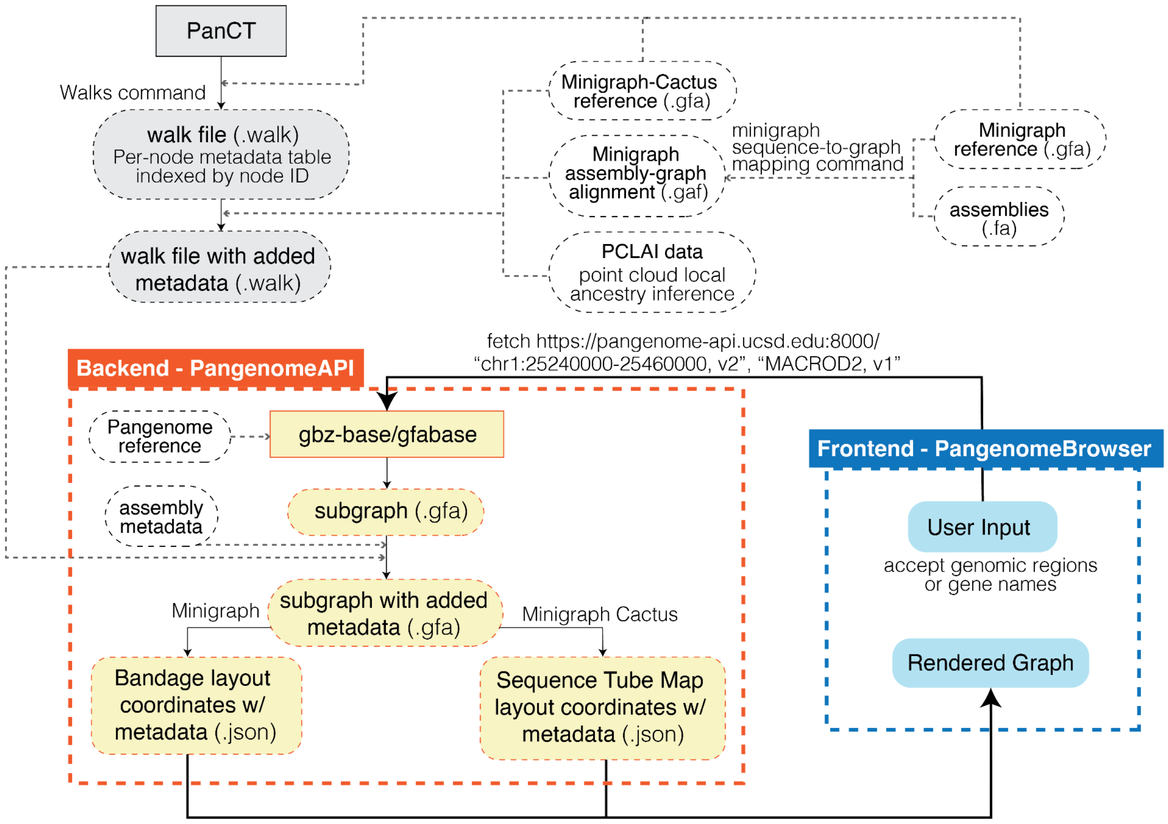



**Browser Architecture.** The front-end interface (the Pangenome Browser, blue box) sends requests to the back-end API (the PangenomeAPI, orange box). For each request, the API extracts a subgraph from the HPRC reference graph, adds per-node metadata and computes the layout. It returns the layout coordinates and metadata to the front end, which renders the graph. The PanCT package (top) performs preprocessing of graphs and other metadata files to improve runtime of API queries. White boxes with dashed outlines indicate HPRC reference data files. Filled boxes with dashed outlines indicate processed data files. Filled rectangles with solid outlines indicate software packages and tools. Thicker black arrows indicate communication between the API and frontend. Thinner arrows represent processing commands.

### Supplementary Fig. 2

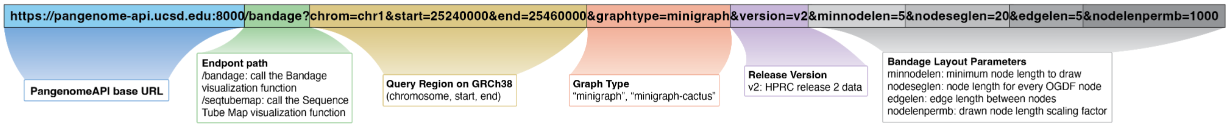


**API Output**



```
{
    "queried_locus": "GRCh38#0#chr1:25240000-25460000",
    "actual_locus": "GRCh38#0#chr1:25200904-25582458",
    "node": {
        "5504+": {
            "name": "5504+", "length": 35895,
            "assembly": [
                {"assembly_name": "HG00408","haplotype": "1",
                 "metadata": [
                     {"sequence_id": "JBHDVK010000002.1","path_strand": "+", "node_strand": "\u003E","start": 25931795,"end": 25967693,
                      "pclai_hg38": {"pclai_coord_system": "GRCh38","coordinates": [0.762, 1.382], "RGB": [255, 114, 53],"confidence_score": "997"},
                      "pclai_asm": {"pclai_coord_system": "assembly","coordinates": [0.765, 1.384],"RGB": [255, 114, 53],"confidence_score": "impainted"},
                      "take": "yes"}, ...]
                }, ...
            ],
            "duplicated_assembly": [],
            "assembly_metadata": {
                "count": {"sex": { "female": 232, "male": 232 },"superpopulation": {"AFR": 140, ...},"population": {"ACB": 24, ...}},
                "frequency": {"sex": { "female": 1.0, "male": 1.0 },"superpopulation": {"AFR": 1.0, ... },"population": {"ACB": 1.0, ... }}
            },
            "default_range": "GRCh38#0#chr1:25200904-25236799",
            "ogdf_coordinates": [{ "x": 5696.0, "y": 2560.0 },{ "x": 5464.0, "y": 2413.0 },{ "x": 5162.0, "y": 2221.0 }]
        }, ...
    },
    "edge": [{ "starting_node": "5504+", "ending_node": "5505+" },{ "starting_node": "5504+", "ending_node": "618382+" },...],
    "sequence": {"5504+":"AGATGAGGTCTC...","5505+":"GTGTGGTAAAAA...",...},
    "assembly": {
        "HG00408#1": {"sequence_id": "JBHDVK010000002.1","region": "25931795-26244085"}, "HG00597#1": {"sequence_id": "CM085766.1","region": "25491473-25873995"},...
    }
}
```



**PangenomeAPI Calls and Output.** An overview of the API call for the Bandage layout of the minigraph graph, which returns a JSON file containing the graph and its metadata for the requested parameters. The text in blue gives the base URL for the hosted API. The query region (gold), graph type (orange), release version (purple) and Bandage layout parameters (gray) can be changed by editing the URL. Opening the API URL in a web browser displays the output directly and allows it to be downloaded. The PangenomeAPI's FastAPI documentation (https://pangenome-api.ucsd.edu:8000/docs) lists the other API calls for Minigraph-Cactus and describes the parameters in detail.

### Supplementary Fig. 3

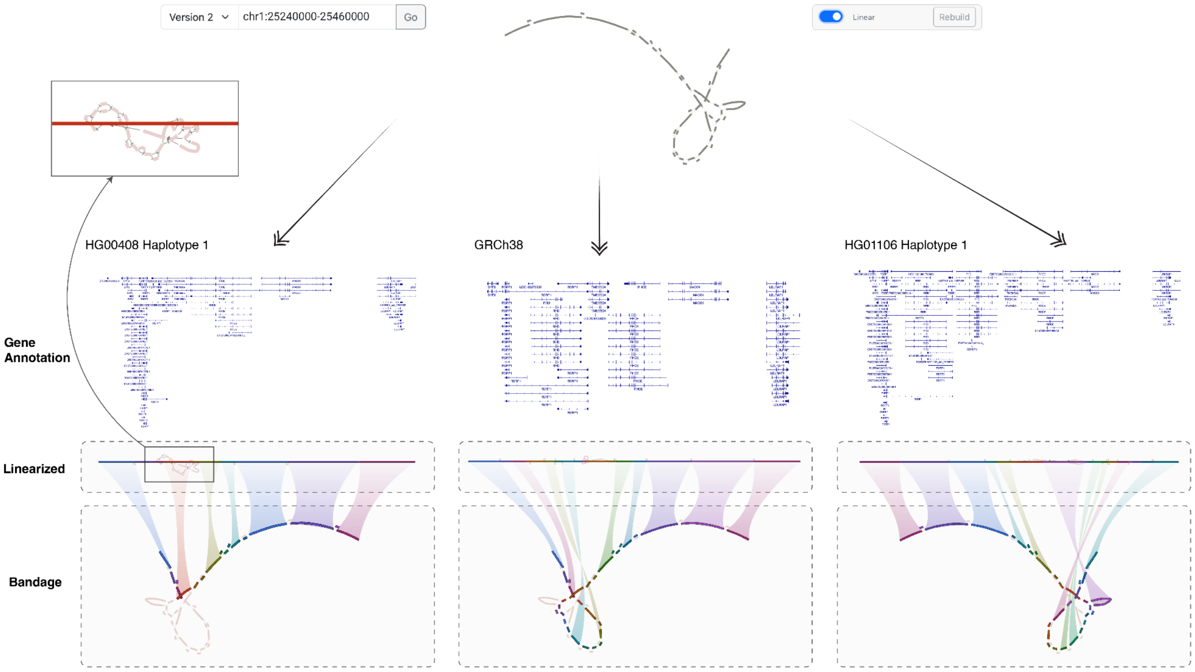


**Linearization Layout.** Linearization layout of the minigraph graph in the *RHD/RHCE* locus using the HPRC release 2 reference on three assemblies - HG00408 Haplotype 1 (left), GRCh38 (middle), and HG01106 Haplotype 1 (right). The nodes on each assembly's path are colored in a rainbow gradient with shaded bands connecting selected nodes in the Bandage layout to the same nodes in the linearized layout. The spine in the linearized layout is scaled by basepair length so its positions line up one-to-one with the gene annotation track. Nodes not present in the spine are shown as diverging paths in gray off of the main linear track. Note, the rainbow gradient is shown here to illustrate the layout process and correspondence between nodes in the linear vs. Bandage layouts but is not shown in the actual browser.

### Supplementary Tables

#### Supplementary Table 1

| Name of Source | File Format | url |
| --- | --- | --- |
| **Release 2** | | |
| Minigraph Reference (GRCh38 Graph) | .gfa | https://s3-us-west-2.amazonaws.com/human-pangenomics/pangenomes/scratch/2025_09_08_minigraph_cactus/hprc-sep8-mc-grch38.sv.gfa.gz |
| Minigraph-Cactus Reference (GRCh38 Graph) | .gfa, .gbz | https://s3-us-west-2.amazonaws.com/human-pangenomics/pangenomes/scratch/2025_09_08_minigraph_cactus/hprc-sep8-mc-grch38.gbz |
| Metadata | .csv | https://github.com/human-pangenomics/hprc_intermediate_assembly/blob/main/data_tables/sample/hprc_release2_sample_metadata.csv |
| CAT Gene Annotations | .gff3 | https://github.com/human-pangenomics/hprc_intermediate_assembly/blob/main/data_tables/annotation/cat/cat_genes_hprc_r2_v1.3.index.csv |
| Assemblies Sequence | .fa | https://github.com/human-pangenomics/hprc_intermediate_assembly/blob/main/data_tables/assemblies_release2_v1.0.index.csv |
| PCA Reference Panel | .tsv | https://github.com/AI-sandbox/hprc-pclai/blob/main/reference_pca_metadata.tsv |
| PCLAI data HPRC (GRCh38-coordinate Based) | .bed | https://github.com/human-pangenomics/hprc_intermediate_assembly/blob/main/data_tables/annotation/pclai/pclai_v1.1_asm_coord_local_hprc_r2.index.csv |

List of HPRC release 2 datasets that are used in the browser and their source urls.
